# PertVC: biologically informed prediction of single-cell transcriptional responses to genetic perturbations

**DOI:** 10.64898/2026.12.16.774720

**Authors:** Guole Liu, Teng Wang, Houxin He, Qi Zhou, Xiaoning Qi, Shuyu Guo, Shaole Chang, Jie Yan, Jiaxin Hu, Haoran Wang, Junyi Liu, Yihao Lin, Shirui Li, Jie Jiang, Guihai Feng, Jing Liu, Yong Wang, Ge Yang, Xin Li

## Abstract

Accurate *in silico* prediction of cellular transcriptional responses to genetic perturbations is critical for deciphering gene regulation and advancing therapeutic discovery. However, a fundamental challenge in virtual cell modeling is the limited generalization across unseen perturbations and cellular contexts, particularly in accurately predicting perturbation-induced differentially expressed genes (DEGs). Here, we introduce PertVC, a biologically informed framework that integrates multi-source prior-guided perturbation encoding and DEG-aware learning to improve the accuracy and generalizability of perturbation response prediction. We further systematically select discriminative evaluation metrics and investigate the factors underlying model generalization, highlighting the importance of perturbation coverage. Across multiple public benchmarks, PertVC achieves state-of-the-art performance in single-gene and combinatorial perturbation prediction, outperforming existing deep learning methods and linear baselines in overall evaluations. Furthermore, PertVC captures biologically coherent transcriptional responses to perturbations of functionally related genes. Together, PertVC provides a biologically grounded framework for accurate perturbation prediction, multidimensional evaluation, and generalization analysis.

## Introduction

Single-cell RNA sequencing (scRNA-seq) has transformed biomedical research by enabling high-resolution characterization of cellular heterogeneity, gene regulatory networks, and disease mechanisms[1]. Gene perturbation experiments, including CRISPR-based knockout, knockdown, activation, and overexpression, are essential for investigating gene functions, identifying therapeutic targets, and understanding cellular responses[2–4]. However, experimental perturbation studies remain costly and time-consuming, particularly when extended to large-scale combinatorial perturbations[5]. Recent advances in artificial intelligence (AI) have enabled *in silico* prediction of transcriptional responses to genetic perturbations, offering a scalable approach to studying gene regulation and prioritizing experimental interventions[6–8].

Computational approaches for single-cell perturbation prediction have evolved from statistical methods to increasingly sophisticated deep learning frameworks[8, 9]. Representative methods include scGen, which employs variational autoencoders and latent space arithmetic to predict perturbation responses[10]; GEARS, which incorporates gene co-expression and Gene Ontology (GO) information through graph neural networks to model single-gene and combinatorial perturbations[9]; and the Compositional Perturbation Autoencoder (CPA), which uses a conditional generative framework to model perturbation effects[8]. More recently, large-scale single-cell foundation models, including scGPT[11], scFoundation[12], Geneformer[13], GeneCompass[14], and STATE[15], have demonstrated the potential of pretrained cellular representations for perturbation prediction through fine-tuning or other adaptation strategies.

Despite these advances, the performance and generalization capabilities of existing models remain difficult to assess consistently across evaluation settings[6, 7, 16]. Recent systematic benchmarks have shown that simple baselines, including mean prediction and linear models, can match or outperform complex deep learning approaches on unseen single-gene and combinatorial perturbation tasks[16]. Conversely, other studies have demonstrated that deep learning models can outperform simple baselines when evaluated using appropriately calibrated and biologically relevant metrics[17]. These findings highlight the sensitivity of model comparisons to evaluation strategies and underscore the need for discriminative metrics that capture biologically meaningful perturbation responses rather than predominantly reflecting global expression similarity.

Beyond evaluation challenges, several limitations remain in current perturbation prediction frameworks. First, how complementary sources of biological knowledge can be combined to improve transfer to unseen perturbations remains an open question. Second, conventional training objectives primarily emphasize global transcriptional reconstruction, which may underrepresent perturbation-induced differentially expressed genes (DEGs) that are critical for understanding cellular responses. Third, although generalization across perturbations, datasets, and cellular contexts is essential for practical applications, the factors contributing to successful generalization remain insufficiently understood. Furthermore, the extent to which improved computational predictions capture biologically coherent responses among functionally related genes remains an important consideration. Addressing these challenges requires biologically informed predictive models, reliable evaluation strategies, and systematic investigation of the factors underlying model performance and generalization.

Here, we introduce PertVC, a biologically informed framework for predicting single-cell transcriptional responses to genetic perturbations. PertVC integrates multi-source biological knowledge and employs a DEG-aware loss function to improve the recovery of perturbation-induced transcriptional changes. We systematically assess and select discriminative evaluation metrics using the previously established discriminative ratio framework (DRF)[17], enabling multidimensional evaluation of perturbation prediction performance. Across multiple public benchmarks, PertVC achieves strong performance in single-gene and combinatorial perturbation prediction, outperforming existing deep learning methods and linear baselines in overall evaluations. Beyond model development and benchmarking, we quantitatively investigate the contributions of perturbation overlap, response strength, and training data diversity to generalization across cellular contexts. Finally, we demonstrate PertVC’s ability to accurately predict biologically meaningful transcriptional responses by comparing its predictions with experimentally observed responses to perturbations of m6A methyltransferase complex components. Together, these analyses establish an integrated framework for biologically informed perturbation prediction, multidimensional performance evaluation, and generalization analysis.

## Results

### Overview of the PertVC framework

We developed PertVC, a deep learning framework for predicting single-cell transcriptional responses to single-gene and combinatorial perturbations. PertVC consists of four key components: pre-trained cell representation extraction, biological prior-guided perturbation encoding, a cell transformation module, and a gene expression decoder trained with a DEG-aware loss function (**Fig. 1a)**.

**Fig. 1.**
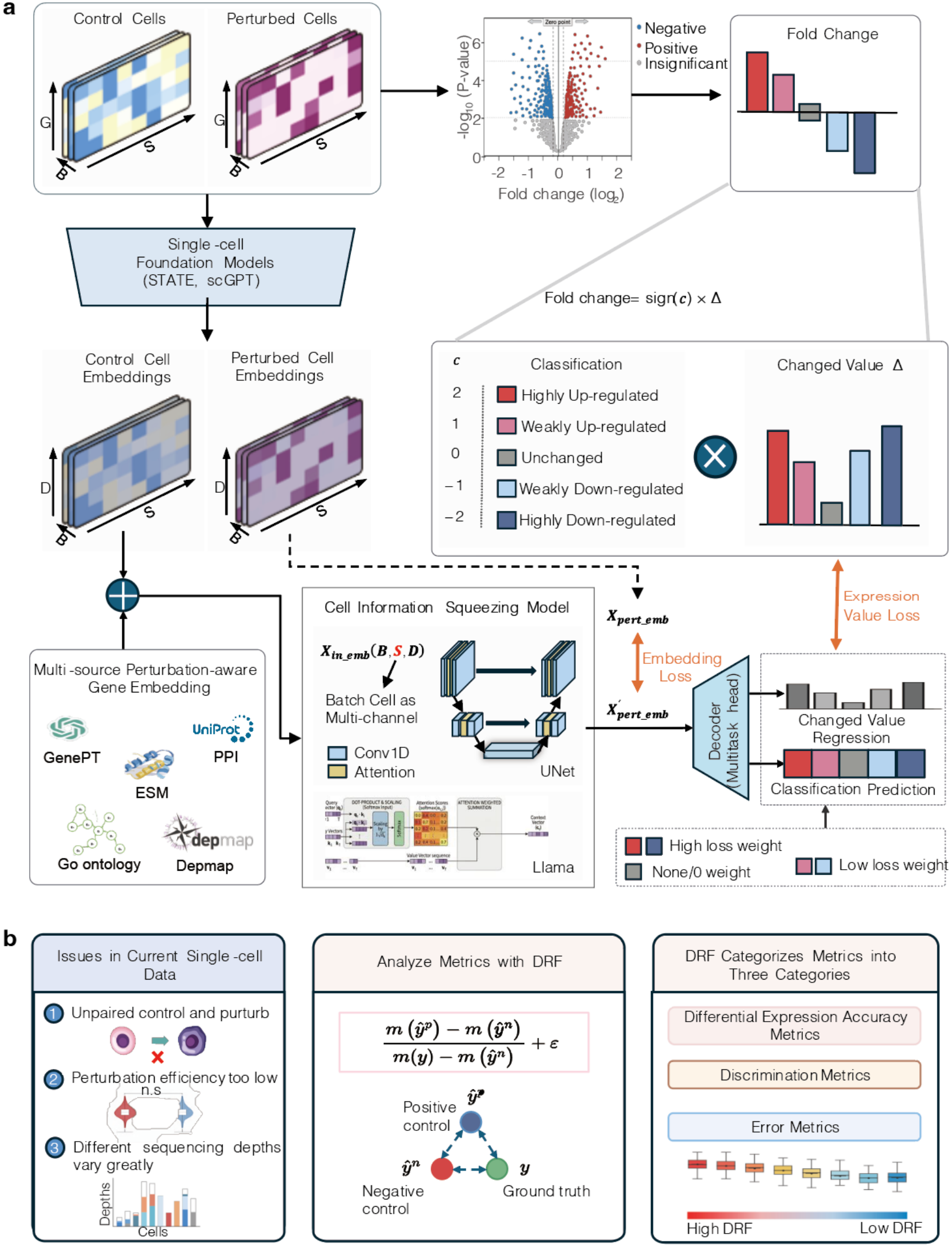
Overview of PertVC and biologically discriminative evaluation metrics. **a**, Schematic overview of the PertVC framework, comprising four components: (1) cell embedding extraction using pretrained single-cell foundation models (STATE and scGPT); (2) multi-source biological prior-guided perturbation encoding integrating representations from ESM, DepMap, protein–protein interaction (PPI) networks, Gene Ontology (GO) and GenePT; (3) a cell transformation module implemented using either a U-Net-based or LLaMA-based architecture; and (4) a gene expression decoder trained with a differentially expressed gene (DEG)-aware loss function. The DEG-aware loss explicitly considers both the magnitude and direction of perturbation-induced gene expression changes. **b**, Schematic illustration of the discriminative ratio framework (DRF) used to assess and select evaluation metrics. DRF evaluates the ability of candidate metrics to distinguish informative predictions from negative controls by comparing empirical and theoretical response ranges. Selected metrics capture complementary aspects of perturbation prediction, including differential expression agreement, perturbation response discrimination and expression prediction error.

PertVC first extracts cell embeddings using pretrained single-cell foundation models: scGPT[11] and STATE[15]. Following the set-based modeling strategy of STATE, control and perturbed cells are organized into corresponding cell populations. To incorporate functional information into perturbation representations, PertVC integrates gene embeddings derived from multiple biological knowledge sources, including Gene Ontology, DepMap, and protein–protein interaction (PPI) networks, as well as pretrained models, including GenePT[18], Geneformer[13] and ESM2[19]. These representations are combined through different fusion strategies to construct knowledge-informed perturbation embeddings.

Conditioned on the perturbation embeddings, the cell transformation module predicts perturbed cell embeddings from control cell embeddings. We explored two alternative architectures for this module: a UNet [20] and a LLaMA-based architecture[21] respectively. The predicted embeddings are aligned with observed perturbed cell embeddings using maximum mean discrepancy (MMD) loss and subsequently decoded into transcriptome-wide gene expression profiles through a lightweight multilayer perceptron (MLP). We introduce a DEG-aware loss to supervise transcriptome-wide gene expression reconstruction, with particular emphasis on accurately predicting the magnitude and direction of perturbation-induced changes in differentially expressed genes (DEGs). Together, the embedding-level MMD loss and gene expression-level DEG-aware loss guide PertVC to predict biologically relevant transcriptional responses.

### Selection of biologically discriminative evaluation metrics

Reliable evaluation of single-cell perturbation prediction remains challenging because observed transcriptional responses reflect both biological heterogeneity and technical variability. For instance, CRISPRi-based perturbations may induce shared stress or immune-related transcriptional responses, complicating the identification of perturbation-specific effects[22]. Consequently, conventional metrics may be dominated by global expression similarity or background variability, potentially favoring uninformative predictions that fail to capture perturbation-specific responses[16].

To address these challenges, we considered three complementary dimensions of perturbation prediction: differential expression agreement, perturbation response discrimination, and expression prediction accuracy (**Fig. 1b**). Differential expression agreement assesses the recovery of perturbation-responsive genes, whereas perturbation response discrimination evaluates whether predicted responses capture perturbation-specific effects from shared or background effects. Expression prediction accuracy measures the agreement between predicted and observed gene expression profiles. Importantly, individual metrics may favor incomplete or uninformative predictions. For example, predicting an average transcriptional response across perturbations may yield favorable expression-level errors while failing to distinguish individual perturbation effects. Evaluating these complementary dimensions is therefore essential for capturing both overall expression accuracy and biologically meaningful perturbation responses.

We adopted the previously established discriminative ratio framework (DRF) [17] to systematically evaluate candidate metrics based on their ability to distinguish positive from negative controls (**Fig. 1b**). We first applied DRF across multiple datasets and found that H1, K562, and RPE1 exhibited the relatively higher mean discriminative ratios (**Supplementary Fig. 1a**), along with a relatively large number of differentially expressed genes (DEGs; **Supplementary Fig. 1b,c**). We therefore selected H1, K562, and RPE1 for subsequent metric selection. Using these three datasets, we prioritized metrics with high discriminative ability within each of the three evaluation dimensions and, when DRF values were comparable, favored metrics with distinct mathematical formulations to reduce redundancy and capture complementary aspects of prediction performance. This process yielded six metrics: DE Spearman, DE Overlap@N, and DE ROC-AUC for differential expression agreement; PDS (cosine) for perturbation response discrimination; and weighted mean squared error (wMSE) and Pearson delta for expression prediction accuracy (**Supplementary Fig. 1d**). Together, these metrics provide a multidimensional evaluation of perturbation prediction, balancing discriminative ability with complementary measures of transcriptional response accuracy.

### PertVC achieves superior performance across diverse perturbation prediction tasks

To systematically evaluate PertVC, we established three benchmark settings: within-cell-line single-gene perturbation prediction, multi-cell-line training for held-out single-gene perturbation prediction, and combinatorial perturbation prediction (**Fig. 2a**). We first characterized publicly available perturbation datasets spanning overexpression (Norman[5] and Joung[23]) and knockdown experiments (K562[24], HEK293[25], HCT116[25], RPE1[24], HepG2[26], Jurkat[26] and H1[27]). These datasets varied substantially in perturbation coverage, efficiency and transcriptional response strength (**Fig. 2b**). Norman, Joung and H1 exhibited pronounced responses, with approximately 3,000 differentially expressed genes (DEGs). In contrast, HEK293 and HCT116 covered more perturbations but exhibited weaker average transcriptional responses. These differences motivated benchmarking across complementary perturbation settings.

**Fig. 2.**
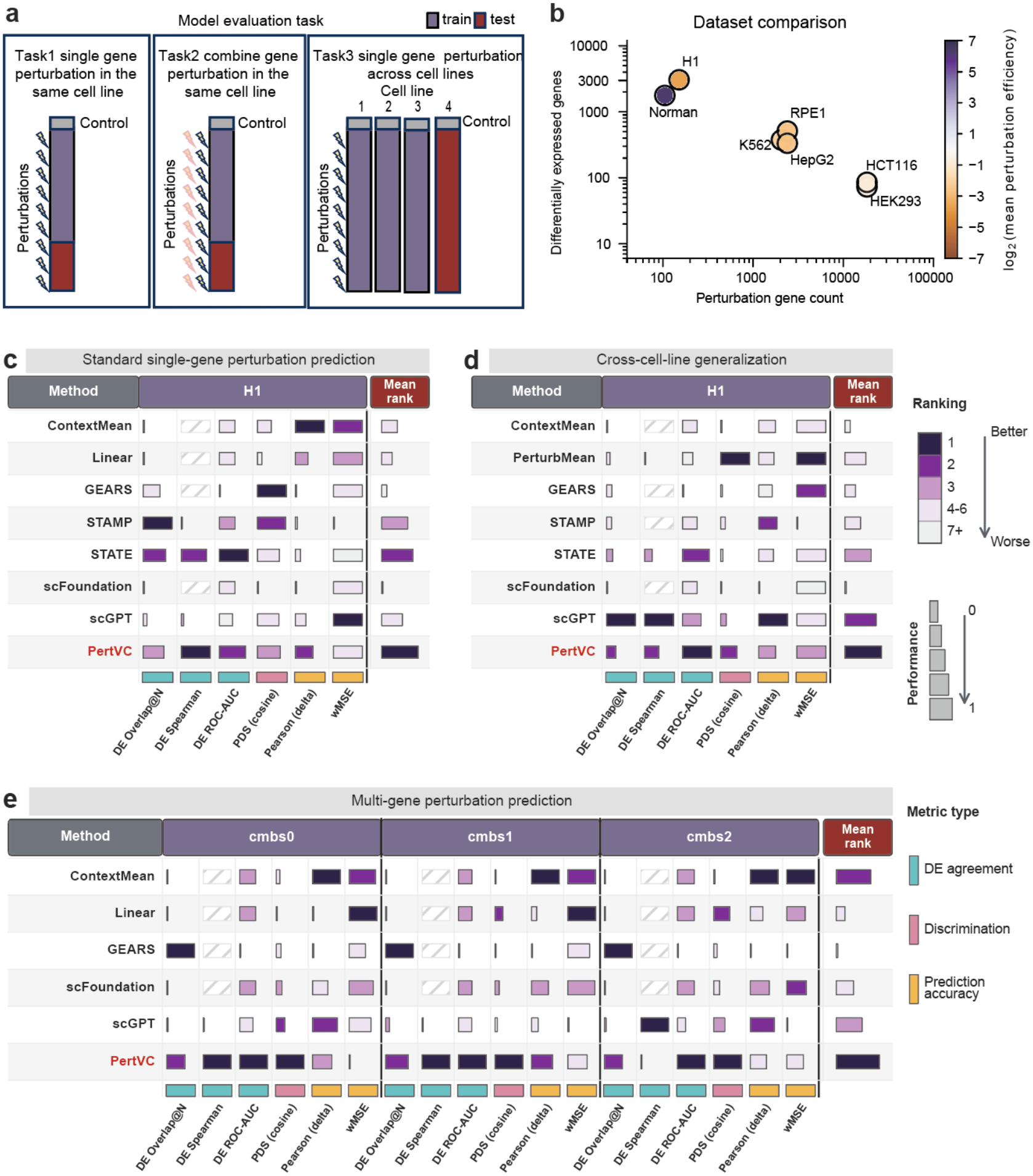
Comprehensive benchmarking of PertVC across single-gene, cross-cell-line and combinatorial perturbation prediction tasks. **a**, Schematic overview of three perturbation prediction settings: within-cell-line single-gene perturbation prediction, cross-cell-line training for held-out single-gene perturbation prediction, and within-cell-line combinatorial perturbation prediction. **b**, Comparison of single-cell perturbation datasets in terms of the number of perturbations and the number of differentially expressed genes (DEGs). Point colors indicate the log2-transformed mean perturbation efficiency. **c**, Performance comparison of PertVC and baseline methods on single-gene perturbation prediction benchmarks on H1 dataset. **d**, Performance comparison on the H1 cross-cell-line training benchmark, in which models are trained using H1 training data together with perturbation data from additional cell lines and evaluated on held-out H1 perturbations. **e**, Performance comparison on three Norman combinatorial perturbation subsets (cmbs0, cmbs1 and cmbs2), stratified by the number of constituent single-gene perturbations observed during training. **c–e**, Heatmaps summarize model performance across six evaluation metrics: DE Overlap@N, DE Spearman, DE ROC-AUC, PDS (cosine), Pearson (delta) and weighted mean squared error (wMSE). Within each dataset and metric, raw values are min–max normalized for visualization, with wMSE inverted so that longer bars indicate better performance. Purple shading indicates the relative rank of each method, with darker colors representing better ranks. The rightmost column shows the mean rank across available metrics, with lower values indicating better overall rankings. Hatched cells denote unavailable or unevaluated results. Bottom color strips distinguish three metric categories: differential expression agreement, perturbation response discrimination and expression prediction accuracy.

We first compared PertVC with existing methods on the H1 single-gene perturbation prediction benchmark (**Fig. 2c**). Model performance was assessed using six metrics selected through the discriminative ratio framework (DRF; Fig. 1b), covering differential expression agreement, perturbation response discrimination and expression prediction accuracy. Normalized metric values and method rankings were visualized together, with the mean rank summarizing overall performance. PertVC demonstrated strong recovery of perturbation-responsive genes, particularly on differential expression agreement metrics, while remaining competitive on other evaluation measures. These results support the effectiveness of PertVC in predicting unseen single-gene perturbations within the same cellular context.

We next evaluated PertVC training on multi-cell-line data (**Fig. 2d**). Models were trained on the H1 training split together with perturbation data from Jurkat, K562-GWPS, K562 and RPE1, and evaluated on held-out H1 perturbations. PertVC achieved the best mean rank among the compared methods, with strong performance across differential expression agreement, perturbation response discrimination and expression prediction accuracy. These results demonstrate that PertVC can effectively leverage perturbation information from multiple cellular backgrounds to predict unseen perturbations in H1.

Finally, we evaluated PertVC’s ability to predict responses to unseen perturbation combinations using the Norman dataset (**Fig. 2e**). These combinations were classified as cmbs0, cmbs1, or cmbs2 when neither, one, or both constituent single-gene perturbations were represented in the training data, respectively. PertVC achieved the best mean rank across all three subsets, maintaining strong overall performance despite differences in the availability of training information for individual perturbation components. These findings highlight its ability to predict transcriptional responses to unseen gene combinations, including those whose constituent single-gene perturbations were absent from training.

Collectively, these results demonstrate the effectiveness of PertVC across single-gene, multi-cell-line training and combinatorial perturbation prediction settings. Its consistent performance across complementary evaluation metrics motivates further investigation into the contributions of its model architecture, biological prior knowledge and DEG-aware learning.

### Systematic evaluation of key components and design choices in PertVC

To assess the contributions of key model components, we systematically evaluated pretrained cell representations, biological prior knowledge, DEG-aware loss configurations, and cell transformation architectures (**Fig. 3**).

**Fig. 3.**
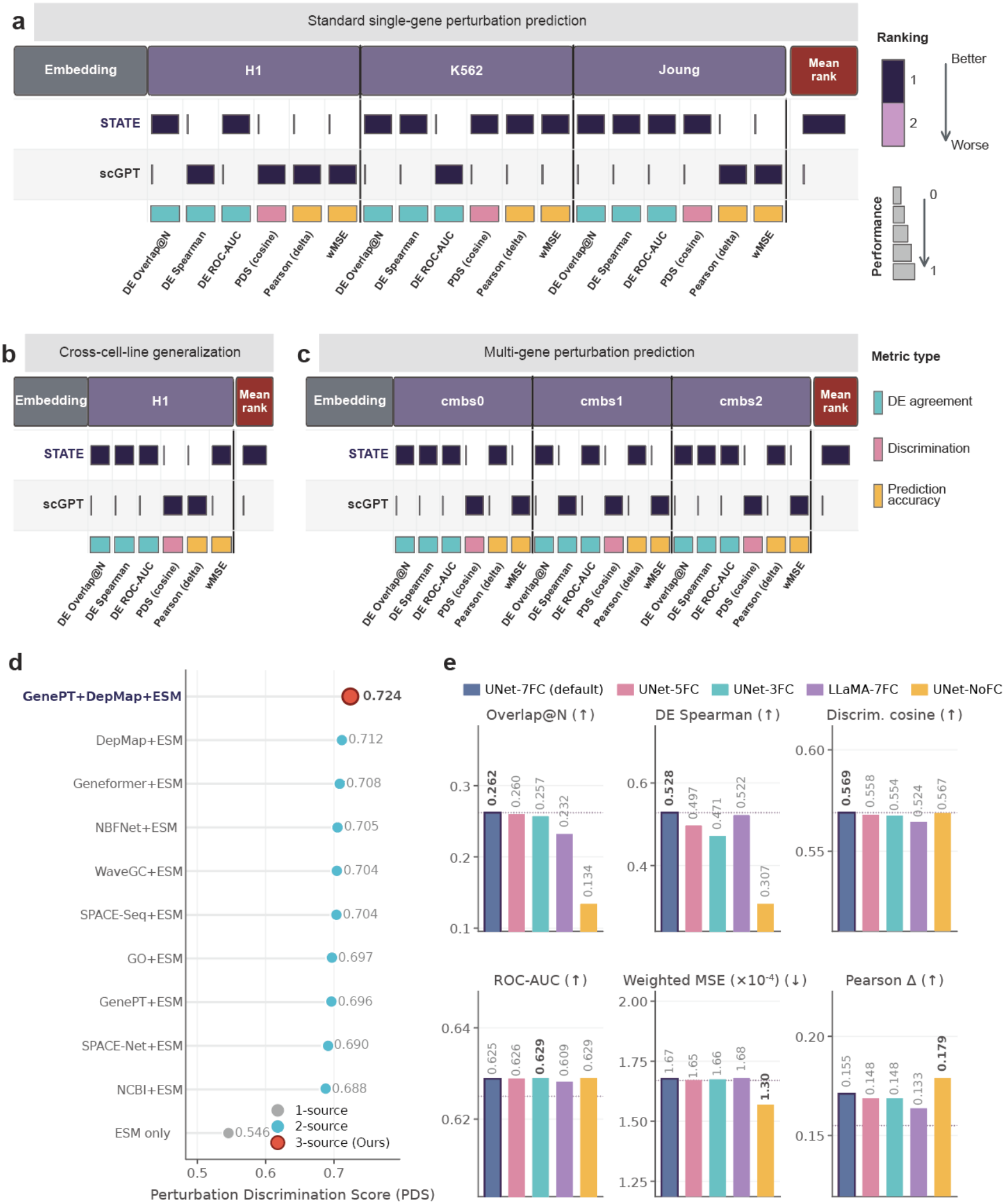
Systematic ablation of cell representations, biological prior knowledge, DEG-aware loss and transformation architectures. **a–c**, Rank-based performance comparisons of three pretrained single-cell foundation models (STATE and scGPT) across within-cell-line single-gene perturbation prediction benchmarks (H1, K562 and Joung; a), multi-cell-line training for held-out H1 perturbation prediction (b), and combinatorial perturbation prediction on three Norman subsets (cmbs0, cmbs1 and cmbs2; c). Color intensity indicates relative rank, with darker colors representing better performance. The rightmost column summarizes the mean rank across six evaluation metrics grouped into differential expression agreement, perturbation response discrimination and expression prediction accuracy. **d**, Comparison of muliple perturbation encoder configurations integrating different combinations of biological prior knowledge and pretrained gene representations, including NCBI, Gene Ontology (GO), GenePT, Geneformer, DepMap and ESM-derived representations. Configurations are evaluated using the perturbation discrimination score (PDS, cosine), which assesses the ability to discriminate perturbation-specific transcriptional responses. The three-source combination of GenePT, DepMap and ESM achieves the highest PDS score among the evaluated configurations and is highlighted. **e**, Effects of DEG-aware fold-change classification loss and cell transformation architecture on six evaluation metrics. The fold-change classification objective is evaluated using non-uniform seven-class (7FC), five-class (5FC) and three-class (3FC) schemes, together with a variant without fold-change classification loss (NoFC). The contributions of different transformation architectures are assessed by comparing U-Net-based and LLaMA-based variants. Model labels indicate the corresponding architecture and loss configuration; for example, UNet-7FC denotes a U-Net-based transformation module trained with the seven-class fold-change classification loss.

We first compared cell embeddings extracted from STATE and scGPT under matched experimental settings across multiple perturbation prediction tasks (**Fig. 3a–c**). In the within-cell-line single-gene benchmarks (H1, K562, and Joung), STATE achieved a better overall mean rank across six evaluation metrics, particularly in differential expression agreement and perturbation response discrimination, whereas scGPT showed advantages on selected expression prediction accuracy metrics (**Fig. 3a**). STATE also achieved the best overall mean rank in the multi-cell-line training benchmark evaluated on held-out H1 perturbations (**Fig. 3b**) and across three Norman combinatorial perturbation subsets (cmbs0, cmbs1, and cmbs2; **Fig. 3c**). These results indicate that STATE provides more effective cell representations across the evaluated perturbation prediction settings.

We next evaluated perturbation encoders incorporating different combinations of NCBI, Gene Ontology (GO), GenePT, Geneformer, DepMap, and ESM2-derived representations (**Fig. 3d**). We used the perturbation discrimination score (PDS, cosine) to specifically assess the ability of different knowledge configurations to distinguish perturbation-specific transcriptional responses. Among the evaluated configurations, the three-source GenePT–DepMap–ESM combination achieved the highest PDS score, suggesting that integrating complementary semantic, functional dependency, and protein sequence information enhances perturbation response discrimination.

To examine DEG-aware learning, we compared non-uniform 7-class, 5-class, and 3-class fold-change classification schemes (**Fig. 3e**). The 7-class scheme achieved the strongest differential expression ranking performance, with DE Spearman decreasing from 0.528 to 0.497 and 0.471 for the 5-class and 3-class alternatives, respectively. Similarly, PDS (cosine) decreased from 0.569 to 0.558 and 0.554, whereas DE Overlap@N showed smaller differences (0.262, 0.260, and 0.257) and DE ROC-AUC remained relatively stable (0.625–0.629). These results indicate that finer fold-change classification improves differential expression ranking and perturbation response discrimination.

Removing the fold-change classification objective (NoFC) substantially reduced DE Overlap@N to 0.134 and DE Spearman to 0.307, while improving Pearson (delta) to 0.179 and reducing wMSE to 1.30 × 10⁻⁴ (**Fig. 3e**). This trade-off highlights the contribution of DEG-aware supervision to recovering perturbation-responsive genes, even when improvements are not consistently reflected by global expression prediction metrics. We further compared U-Net– and LLaMA-based transformation architectures under matched loss configurations. Replacing U-Net with LLaMA yielded comparable DE Spearman (0.522 versus 0.528) but lower PDS (cosine) (0.524 versus 0.569) and DE ROC-AUC (0.609 versus 0.625), indicating a more favorable performance profile for U-Net under the evaluated configuration.

Collectively, these ablations demonstrate the contributions of cell representations, biological prior knowledge, DEG-aware learning, and transformation architecture to PertVC performance. Unless otherwise specified, the reference PertVC configuration used throughout this study consists of STATE embeddings, GenePT–DepMap–ESM perturbation encoding, and a U-Net-based transformation module with 7-class DEG-aware supervision.

### Dissecting the factors underlying perturbation prediction generalization

To investigate the factors associated with perturbation prediction generalization, we examined the effects of perturbation overlap, source cellular context, transcriptional response strength, and training data diversity on cross-cell-line prediction performance, using H1 as the target cell line (**Fig. 4**).

**Fig. 4.**
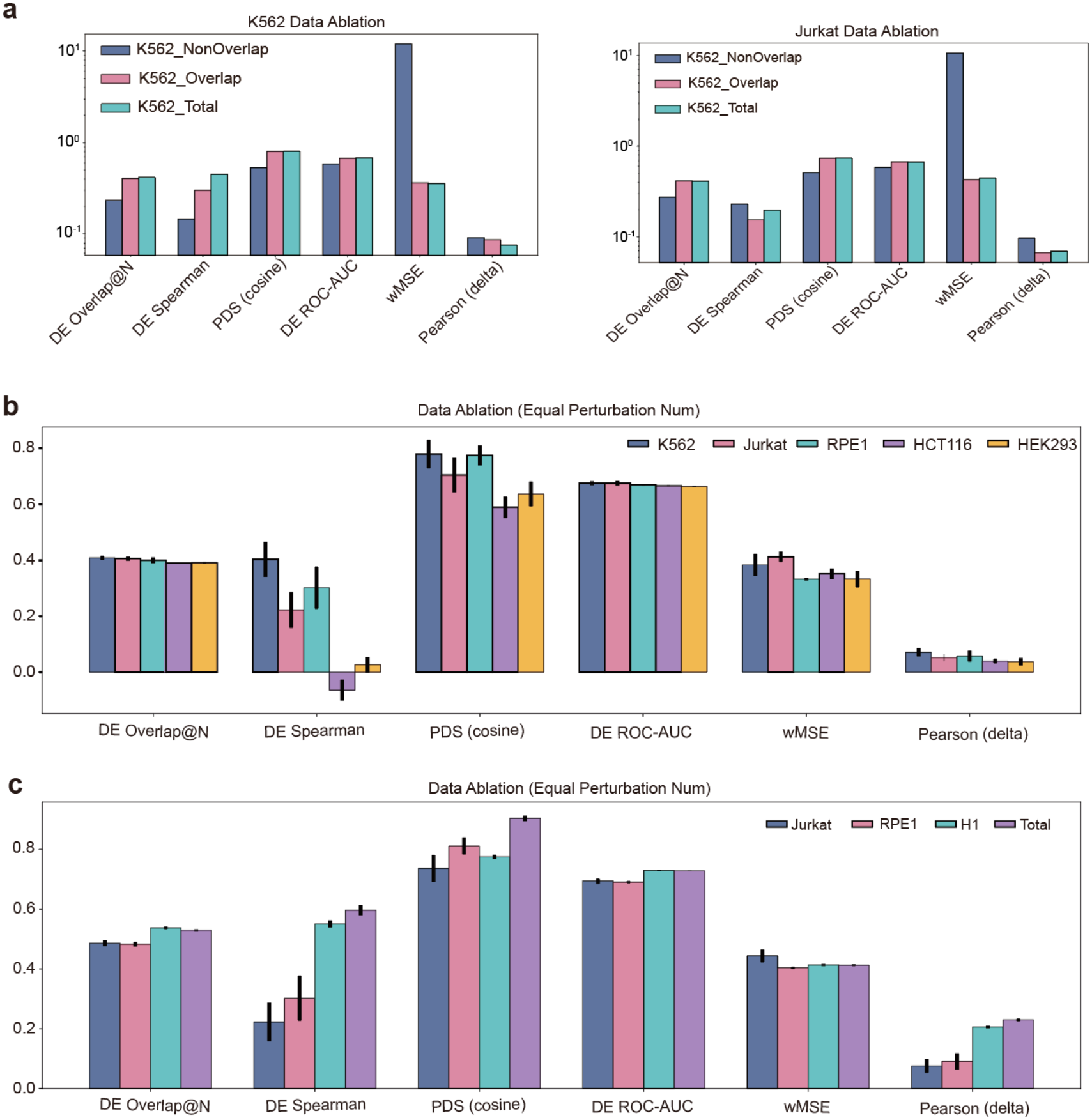
Dissecting the factors underlying perturbation prediction generalization across cellular contexts. **a**, Effects of perturbation overlap on cross-cell-line prediction performance. PertVC models trained on K562 and Jurkat perturbation data using overlapping perturbations, non-overlapping perturbations, or their combination were evaluated on the H1 target dataset. Performance was compared across differential expression agreement, perturbation response discrimination, and expression prediction accuracy metrics. **b**, Effects of source cellular context on cross-cell-line prediction performance. PertVC models were independently trained on K562, Jurkat, HCT116, and HEK293 datasets with matched perturbation counts and evaluated on held-out H1 perturbations. **c**, Effects of perturbation and cell-line diversity on cross-cell-line prediction performance. Models trained using different combinations of perturbations and cellular contexts were compared across complementary evaluation metrics to assess the contributions of perturbation coverage, cellular diversity, and their joint integration.

We first investigated whether prediction performance depended on the presence of the target perturbations in the source-cell training data. Using K562 and Jurkat perturbation data, we compared models trained on overlapping perturbations, non-overlapping perturbations, or their combination (**Fig. 4a**). Training on overlapping perturbations improved differential expression agreement and perturbation response discrimination compared with non-overlapping perturbations, while combining both groups yielded the highest DE Spearman. In contrast, Pearson (delta) showed an opposite trend, decreasing with overlapping perturbations and further declining when both groups were combined. Additional analyses using RPE1 as the source cell line provided further evidence of the influence of perturbation overlap across cellular backgrounds (**Supplementary Fig. 2a**). These results indicate that perturbation overlap affects different aspects of prediction performance differently.

We next assessed the influence of source cellular context by independently training models on K562, Jurkat, HCT116, and HEK293 datasets with matched perturbation counts (**Fig. 4b**). Despite differences in cellular background, these models exhibited comparable performance on held-out H1 perturbations, particularly in DE Overlap@N and PDS (cosine). These findings suggest that perturbation information learned from different cellular backgrounds can retain predictive utility in the target context. We also examined the relationship between transcriptional response strength and prediction performance (**Supplementary Fig. 2b**). Response strength, approximated by the number of experimentally observed differentially expressed genes (DEGs), was strongly correlated with DE Overlap@N (Pearson’s r = 0.891), indicating that perturbations inducing more extensive transcriptional responses tended to exhibit higher differential expression recovery.

Finally, we investigated the contributions of perturbation and cell-line diversity to cross-cell-line prediction (**Fig. 4c**). Increasing perturbation diversity yielded larger performance gains than increasing cell-line diversity alone, improving DE Spearman by approximately 116%, PDS (cosine) by 17%, and Pearson (delta) by 150% under the evaluated comparison. Integrating both perturbation and cell-line diversity provided additional improvements, particularly in DE Spearman and Pearson (delta). These results suggest that expanding perturbation coverage is particularly beneficial for predictive generalization, while incorporating additional cellular contexts provides complementary information.

Collectively, these analyses reveal that cross-cell-line prediction performance depends on the composition of the training data and the characteristics of the target perturbations, with effects that vary across evaluation metrics. Within the settings examined, expanding perturbation coverage provided greater benefits than increasing cell-line diversity alone, highlighting perturbation coverage as a key consideration in training dataset design.

### PertVC captures biologically coherent responses to protein-complex perturbations

To assess the biological relevance of PertVC predictions, we examined perturbation-specific performance and its association with known protein complexes. Across 150 held-out H1 perturbations, PertVC generally showed improved recovery of experimentally observed differentially expressed genes (DEGs) compared with STATE across five DE Overlap cutoffs (**Fig. 5a**). Ranking perturbations by their improvements in perturbation discrimination score (ΔPDS) revealed pronounced gains for several protein-complex-associated genes, particularly METTL3 and METTL14, two core components of the m6A methyltransferase complex, with ΔPDS values reaching 0.97 (**Fig. 5b**).

**Fig. 5.**
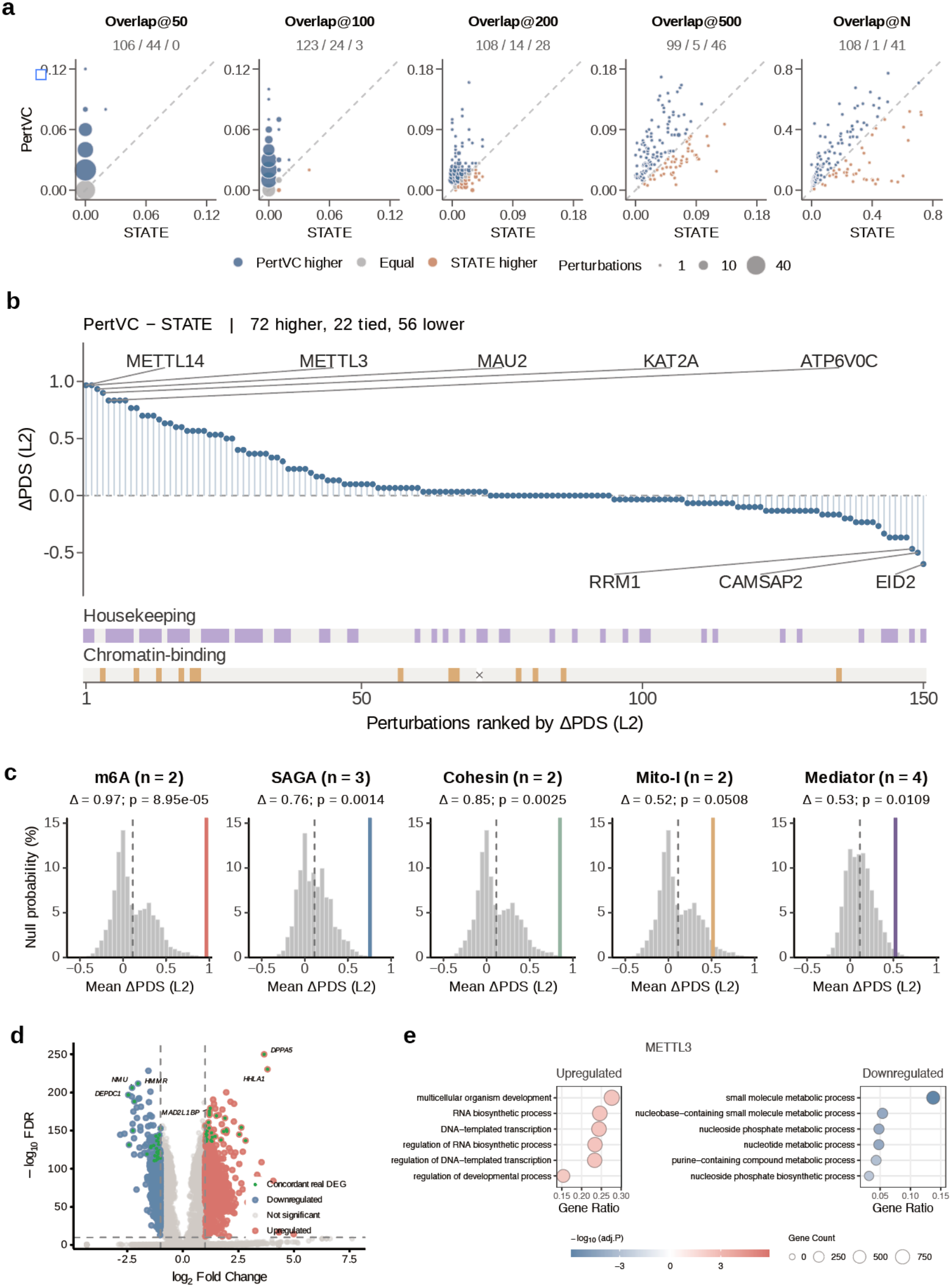
PertVC improves prediction of selected protein-complex perturbations and captures biologically coherent m6A-associated responses. **a**, Paired comparisons of PertVC and STATE across DE Overlap@50, @100, @200, @500 and @N for 150 held-out H1 perturbations. Horizontal and vertical axes show STATE and PertVC scores, respectively; the diagonal marks equal performance. Blue, grey and orange indicate higher PertVC scores, ties and higher STATE scores. Counts above each plot follow this order (n = 150 per cutoff); point area indicates the number of perturbations sharing each coordinate. **b,** Ranked differences in perturbation discrimination score (PDS), with ΔPDS = PDS(PertVC) − PDS(STATE). Positive values favour PertVC. Lower tracks annotate housekeeping and chromatin-binding genes; a cross marks an unmapped symbol. **c**, Exact null distributions of mean ΔPDS for the m6A methyltransferase, SAGA, Cohesin, Mitochondrial Complex I and Mediator complexes. Coloured lines mark observed means; grey dashed lines mark the overall mean. P values are exact upper-tail probabilities. **d**, Predicted METTL3-knockdown response. Red and blue indicate upregulated and downregulated genes with |log₂FC| ≥ 1 and false discovery rate (FDR) < 10⁻¹⁰. Green centres mark selected predicted differentially expressed genes (DEGs) with significant, same-direction experimental changes. Values above −log₁₀(FDR) = 250 are displayed at 250. **e**, Gene Ontology (GO) biological-process terms significant in both predicted and experimental METTL3 responses within the same direction. Dot size and horizontal position show predicted gene count and gene ratio. Colour encodes the signed −log₁₀ of the larger adjusted P value from the predicted and experimental analyses: positive for upregulation and negative for downregulation.

We next examined whether PertVC’s predictive gains were concentrated in perturbations targeting components of known protein complexes. For each of five complexes, we compared the mean ΔPDS across its evaluated components with the corresponding null distribution (**Fig. 5c**). Mean ΔPDS was significantly elevated for the m6A methyltransferase, SAGA, Cohesin, and Mediator complexes (Benjamini–Hochberg-adjusted *P* < 0.05). Consistent with these complex-level results, 12 of the 13 perturbations targeting components of the five complexes showed positive ΔPDS, compared with 60 of the 137 remaining perturbations (92.3% versus 43.8%; one-sided Fisher’s exact test, *P* = 0.000693; **Supplementary Fig. 3a**). Together, these results indicate that PertVC’s predictive gains were disproportionately associated with perturbations targeting protein-complex components.

Given that METTL3 and METTL14, two core components of the m6A methyltransferase complex, exhibited the largest improvements in PDS among all evaluated perturbations, we further examined their predicted knockdown responses to assess whether PertVC captures biologically coherent transcriptional changes following perturbations of functionally related genes. Their predicted gene-level log2 fold changes were positively correlated (Pearson’s r = 0.598), with 98.3% of shared predicted DEGs showing concordant directions of change (**Supplementary Fig. 3b**). Both perturbations exhibited predicted downregulation of cell cycle-associated genes, including PLK1, RRM2, and HMMR, and upregulation of genes associated with pluripotency or differentiation, including DPPA5 and CDH2 (**Fig. 5d and Supplementary Fig. 3c**). These observations are consistent with reported associations of PLK1 with METTL3-mediated m6A regulation[28] and DPPA5 with pluripotency-associated processes[29].

Gene Ontology (GO) enrichment analysis further revealed biologically related transcriptional programs following METTL3 and METTL14 knockdown (**Fig. 5e and Supplementary Fig. 3d**). Predicted downregulated genes were enriched in chromosome segregation and mitotic cell cycle processes, whereas predicted upregulated genes were associated with rRNA metabolism and non-coding RNA processing. These results suggest that PertVC captures coordinated changes in cell cycle and RNA processing programs following perturbation of the m6A methyltransferase complex, providing biological context consistent with reported roles of m6A regulation[30–34].

Collectively, these analyses show that PertVC’s predictive gains are enriched among perturbations targeting protein-complex components and that its predictions capture biologically coherent responses to perturbations of functionally related genes, supporting the biological relevance of its predictions.

## Discussion

In this study, we present PertVC, a biologically informed framework for predicting single-cell transcriptional responses to genetic perturbations. By integrating pretrained cell representations, multi-source biological prior knowledge, and DEG-aware learning, PertVC demonstrates strong performance across single-gene and combinatorial perturbation benchmarks, outperforming existing deep learning methods and linear baselines in overall evaluations. Its second-place finish in the final Generalist Track of the 2025 Virtual Cell Challenge further supports its competitive performance in an independent benchmark (**Supplementary Fig. 4**). Beyond predictive performance, our study systematically examines model design choices, investigates factors associated with generalization, and evaluates the biological relevance of predicted perturbation responses.

Two complementary design strategies underpin PertVC. First, multi-source biological knowledge provides informative perturbation representations, with GenePT–DepMap–ESM achieving the highest perturbation discrimination score among the evaluated configurations. Second, DEG-aware learning emphasizes the magnitude and direction of perturbation-induced expression changes during transcriptome-wide reconstruction. Removing the fold-change classification component substantially reduced differential expression recovery while improving certain expression prediction metrics, revealing a trade-off between recovering perturbation-responsive genes and minimizing global prediction errors. These findings underscore the importance of training objectives that prioritize biologically relevant transcriptional changes.

Reliable evaluation is equally important for perturbation prediction. Previous benchmarks have reported contrasting conclusions regarding deep learning approaches and linear baselines, partly reflecting differences in evaluation protocols and metrics. Using the previously established discriminative ratio framework (DRF), we selected complementary metrics covering differential expression agreement, perturbation response discrimination, and expression prediction accuracy. The DEG-aware loss ablation and perturbation-overlap analyses revealed that improvements in differential expression recovery do not necessarily translate into gains across all expression prediction metrics. These observations highlight the value of multidimensional evaluation for interpreting model performance and reconciling differences across benchmarking studies.

Our generalization analyses identified perturbation-related characteristics as important factors associated with prediction performance across cellular contexts. Greater perturbation overlap was generally associated with improved differential expression recovery, while transcriptional response strength showed a strong positive correlation with DE Overlap@N. Models trained on different source cell lines exhibited comparable performance under matched perturbation counts. Moreover, increasing perturbation diversity yielded larger performance gains than increasing cell-line diversity alone under the evaluated conditions, with joint training providing complementary benefits. These findings suggest that broad perturbation coverage is particularly important for developing generalizable prediction models, although the relative contributions of perturbation and cellular diversity may depend on the training data and evaluation setting.

Beyond benchmark performance, PertVC captured biologically coherent responses to perturbations of functionally related genes. Predictive improvements were enriched among selected protein-complex components, particularly those of the m6A methyltransferase complex. The correlated METTL3 and METTL14 knockdown responses, together with functional agreement between predicted and experimental METTL3 responses, suggest that PertVC can recover biologically relevant transcriptional programs beyond conventional prediction metrics.

Several limitations remain. PertVC currently focuses on transcriptional responses without explicitly modeling additional regulatory layers, such as chromatin accessibility and protein abundance. The trade-off between differential expression recovery and global prediction accuracy highlights opportunities to refine DEG-aware learning, while generalization remains influenced by perturbation coverage and cellular context. Moreover, the biological relevance of predicted responses requires further experimental validation. Future integration of multi-omics information, improved learning objectives, and uncertainty-aware prediction may enhance model reliability and generalizability. With further development and experimental validation, PertVC could support therapeutic target prioritization, industrial cell engineering, and the rational design of genetic interventions, including future extensions to cis-regulatory element perturbations.

## Methods

### Datasets

#### Data Preprocessing and Standardization

To construct a unified and standardized pan-perturbation data repository, we collected and integrated diverse public large-scale perturbation datasets. The cell lines utilized in this study encompass Norman[5], Joung[23], K562[24], HEK293[25], HCT116[25], RPE1[24], HepG2[26], Jurkat[26] and H1[27].

Given the inherent heterogeneity in metadata and feature spaces across these data sources, we systematically harmonized all expression matrices. The preprocessing workflow consists of two primary alignments:

**1) Feature Space Alignment**: We standardized gene identifiers and symbols based on the Ensembl database reference. All single-cell and bulk expression profiles were computationally projected into a unified feature space comprising approximately 18,000 core genes. During this transformation, expression counts for redundant gene symbols were aggregated, missing target genes in the reference were zero-padded, and unmapped external genes were discarded. The reference gene annotations and identifiers used for feature space alignment were obtained from the Ensembl database (https://www.ensembl.org).
**2) Perturbation Label Harmonization**: Perturbation metadata and guide RNA targets were aligned to a consistent nomenclature. Various negative control labels across different experimental batches were uniformly re-annotated as non-targeting.

### PertVC tokenization, architecture

We developed a novel deep learning framework for predicting single-cell transcriptomic responses to gene perturbations. The model leverages pretrained single-cell foundation models for cell representations, incorporates rich biological prior knowledge for perturbation encoding, and employs a cell transformation module followed by a gene expression decoder. Given a control (unperturbed) cell population and a target perturbation (single-gene or multi-gene), the model predicts the corresponding perturbed cell population at single-cell resolution.

### Cell embedding extraction using foundation models

Let *x* ∈ ℝ*^N^*^×*G*^ denote the normalized gene expression matrix for *N* cells and *G* genes. For each perturbation *p*, we construct paired control and perturbed sets.

We first obtain high-quality cell embeddings using pretrained single-cell foundation models, including scFoundation[12], scGPT[11], and STATE[15]. These models capture rich contextual representations of cellular states from large-scale single-cell atlases.

For a given cell *i* with expression vector ***x_i_*** ∈ ℝ*^G^*, the cell embedding is computed as:

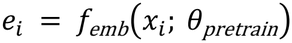

where *f_emb_* represents the encoder from scFoundation, scGPT, or the State Embedding (SE) component of STATE, and *θ_pretrain_* denotes the frozen pretrained parameters.

For a set of *M* control cells, we obtain the control cell embedding set:

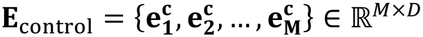

where *D* is the embedding dimension. Similarly, real perturbed cell embeddings 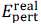 are extracted from perturbed cells for supervision.

Inspired by the STATE framework[15], which models perturbation effects across sets of cells while accounting for cellular heterogeneity, we group cells into control cell sets (unperturbed) and perturbed cell sets within matched experimental contexts. This set-based representation enables the model to capture population-level responses rather than isolated single-cell predictions.

### Prior Knowledge-Based Gene Perturbation Encoding

To generate semantically rich perturbation representations, we integrate multiple biological priors, including Gene Ontology (GO) annotations, DepMap data, Protein-Protein Interaction (PPI) networks, and signaling pathways. Specifically, we curate multiple categories of gene-level embedding sources: (1) ESM-2 protein sequence embeddings, obtained by extracting the CLS-token representation from the last layer of the pretrained ESM-2 protein language model for each gene’s protein product; (2) GenePT embeddings, two types of gene embeddings derived from different sources of functional annotations: GenePT_NCBI, generated from NCBI gene summaries, and GenePT_NCBI_UniProt, generated from combined NCBI gene summaries and UniProt protein annotations. For simplicity, we refer to these two embeddings as NCBI and GenePT, respectively, throughout this study. (3) Gene Ontology (GO) embeddings, derived from GO biological process, molecular function, and cellular component annotations; (4) NCBI gene description embeddings; (5) SPACE network-based embeddings derived from protein–protein interaction topology[35]; (6) SPACE sequence-based embeddings[35]; (7) WaveGC gene embeddings[36]; and (8) DepMap CRISPR gene-effect scores, capturing gene essentiality profiles across hundreds of cancer cell lines from the Broad Institute’s Project Achilles.

For each gene, the raw embeddings from the selected sources are concatenated into a single high-dimensional vector. Principal component analysis (PCA) is then applied to the concatenated vector to project it to a target dimension d (e.g., 256, 512, 768, or 1,024), removing redundancy while preserving cross-source variance. The resulting PCA-compressed gene perturbation embedding is passed through a learnable linear projection layer followed by layer normalization to produce the final perturbation token e_p_ ∈ ℝ^D_p_^ fed into the cell transformation module.

### Cell Transformation Module

Cell transformation module (f_trans_) takes the control cell embedding set and the perturbation embedding as input and predicts the perturbed cell embedding set:

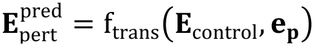

We extensively ablated different architectures for *f*_trans_, including UNet[20] variant and LLaMA[21]. The U-Net variant adopts a one-dimensional encoder-decoder architecture designed for perturbation-induced cell-state transformation. Given a set of control-cell embeddings and the corresponding perturbation embedding, the model predicts the latent representations of perturbed cells. Specifically, control-cell embeddings and perturbation embeddings are first projected into a shared latent space and combined through element-wise addition. The resulting cell sequence is processed by a symmetric 1D U-Net operating along the cell dimension. Each encoder stage consists of a residual convolutional block followed by a multi-head self-attention module, enabling the model to capture both local neighborhood structure and long-range interactions among cells. Down-sampling is performed using strided 1D convolutions, while the decoder progressively restores sequence resolution through transposed convolutions and skip connections. At the bottleneck, an additional residual-attention block aggregates global perturbation information before reconstruction. Encoder features are fused with decoder features through skip connections and 1×1 convolutional projections. The final output layer predicts perturbation-conditioned cell embeddings with the same dimensionality as the input representation.

The model is trained using a distribution-level objective based on Energy Distance and Sinkhorn Optimal Transport losses, encouraging the predicted cell population to match the distribution of experimentally observed perturbed cells:

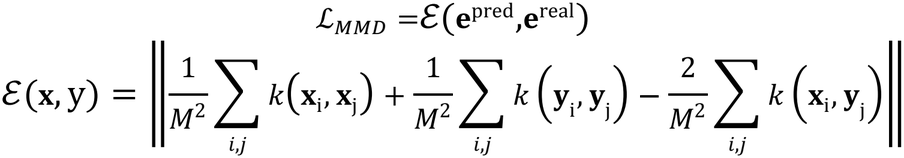

where k(⋅,⋅) is a Gaussian kernel. This loss encourages distributional matching across the cell population.

### Gene Expression Decoder and DEG-Inspired Loss Function

The predicted perturbed cell embeddings 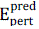 are fed into a gene expression decoder f_dec_. Concretely, f_dec_ is implemented as a residual multilayer perceptron in which each block applies layer normalization before a linear transformation, a GELU nonlinearity and dropout, all wrapped by an identity shortcut connection. Instead of reconstructing the true perturbed expression matrix ΔX, the decoder directly predicts two change-related outputs: the absolute change magnitude *δ*^^^ and the discrete change-level τ^:

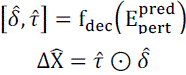

where ⊙ denotes element-wise multiplication and τ^ is defined under different classification granularities. For example, in the 3-level setting, *τ* ∈ {−1,0,1}, representing down-regulation, no significant change, and up-regulation, respectively. In the 5-level setting, *τ* ∈ {−2, −1,0,1,2}, which further distinguishes weak and strong down- or up-regulation. Similarly, the 7-level setting uses *τ* ∈ {−3, −2, −1,0,1,2,3}, to capture finer-grained perturbation effects.

By framing the prediction as a multi-class task via *τ*, we introduce a novel, DEG-inspired loss function. This allows the network to logically map *τ* = 0 to non-DEGs (background noise) while focusing its representational capacity on DEGs *τ* ≠ 0), explicitly penalizing errors based on the biological magnitude of the expression shift. To effectively operationalize this biological intuition, we formalize the DEG-inspired loss function, denoted as ℒ*_DEG_*, as a multi-task learning objective that synergistically combines continuous regression and discrete classification. The loss is computed as follows:

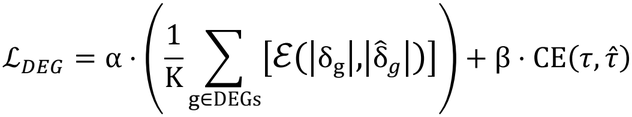

where, K denotes the number of differentially expressed genes (DEGs). δ_g_ and *δ̂*_g_ represent the true and predicted changes of gene *g*.

The total loss combines an embedding-level MMD loss, which aligns the predicted perturbed cell embeddings E_pert_^pred^ with the true perturbed cell embeddings, and the DEG-guided loss:

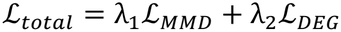

### Training and Optimization

Models were trained end-to-end using the AdamW optimizer with a linear-warmup, cosine-decay learning rate schedule. The base learning rate was set to 1 × 10^−4^ and linearly warmed up over the first 2000 steps before being annealed to zero by a half-cosine decay. Each model was trained for 40000 steps, with a batch of 16 cell sentences of 128cells. Extensive ablation studies were conducted to assess architecture choices, prior combination strategies, and loss weight configurations. Generalization analyses encompassed three settings: cross-cell-line with identical perturbations, cross-perturbation within the same cell line, and combined cross-cell-line/perturbation scenarios. All experiments were implemented in PyTorch and executed on NVIDIA A100/A800 GPUs.

### Evaluation metrics for Perturbation Prediction

#### DE Spearman

DE Spearman evaluates whether a model can correctly predict the overall strength of differential expression responses across perturbations. In cell-eval, this metric mainly corresponds to de_spearman_sig, which first counts the number of significant DE genes for each perturbation in both the observed and predicted data, and then computes the Spearman correlation between these two sets of counts. This metric focuses on whether the relative ranking of perturbation response strength is preserved across perturbations, rather than whether individual gene expression values are matched exactly. A value closer to 1 indicates that the model better preserves the relative strength of true differential expression responses.

#### DE Overlap@N

DE Overlap@N measures how well the model recovers the top-ranked differentially expressed genes. In cell-eval, overlap_at_N compares the top N DE genes from the observed data with the top N DE genes from the predicted data, usually ranked by absolute log2 fold change after differential expression analysis. This metric evaluates whether the model can identify the most biologically responsive genes under each perturbation. A higher value indicates better recovery of the true top DE genes.

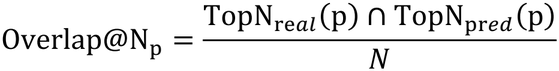

#### DE ROC-AUC

DE ROC-AUC evaluates whether the model can distinguish truly significant DE genes from non-significant genes. In cell-eval, genes with FDR < 0.05 in the observed data are treated as true positives, and predicted DE significance scores are used to rank genes, typically through -log10(predicted FDR). The ROC-AUC score summarizes performance across different classification thresholds. This metric captures the model’s ability to prioritize truly significant DE genes over background genes. A value closer to 1 indicates stronger discrimination ability.

#### PDS (cosine)

PDS (cosine) is perturbation discrimination score, it evaluates whether each predicted perturbation effect is most similar to its corresponding observed perturbation effect. In cell-eval, discrimination_score_cosine computes perturbation effects for all perturbations and compares each predicted effect against all observed effects using cosine distance. The score is based on the normalized rank of the correct perturbation match. This metric tests whether the model preserves perturbation-specific transcriptional response patterns rather than producing generic average responses. A value closer to 1 indicates that predicted perturbation effects are more accurately matched to their true counterparts.

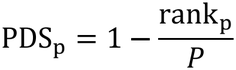

where *rank_p_* is the zero-based rank of the true perturbation *p* among all observed perturbations sorted by cosine distance to the predicted effect of *p*, and *P* is the number of perturbations.

#### wMSE

wMSE is weighted mean squared error, it measures prediction error while assigning greater importance to genes with stronger differential expression signals. In our implementation, the weight *score_p_*_,g_ for gene *g* under perturbation *p* is derived from differential expression scores computed from the observed data relative to the control condition. The absolute DE scores are normalized and squared to produce gene-specific weights, and the weighted squared error between predicted and observed mean expression values is then averaged. This metric emphasizes prediction accuracy for biologically responsive genes instead of treating all genes equally. Lower wMSE values indicate better predictive accuracy, especially for genes most affected by the perturbation.

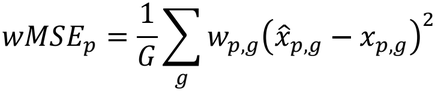

Where 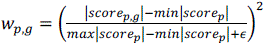, *x* denotes the gene expression value.

#### Pearson (delta)

Pearson (delta) measures the linear agreement between predicted and observed perturbation-induced expression changes relative to the control condition. In cell-eval, pearson_delta first computes the mean expression difference between each perturbation and the control for both predicted and observed data, and then calculates the Pearson correlation between the predicted and observed delta vectors. This metric evaluates whether the model captures the overall direction and magnitude of transcriptional changes induced by perturbation. A value closer to 1 indicates stronger agreement with the true perturbation response.

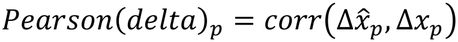

where Δ*x_p_* = *mean*(*x_p_*) − *mean*(*x_control_*) and Δ*x̂_p_* = *mean*(*x̂_p_*) − *mean*(*x̂_control_*), *x_p_*, *x̂_p_* denotes the observed, predicted data for perturbation *p*, *x_control_* denotes the control data.

### Protein-complex and m6A perturbation analyses

L2-based PDS (cell-eval discrimination_score_l2) was used for the perturbation-ranking and protein-complex analyses in Fig. 5b,c and Supplementary Fig. S5b. For each of 150 held-out H1 targets, ΔPDS was defined as PDS(PertVC) − PDS(STATE). The m6A methyltransferase, SAGA, Cohesin, Mitochondrial Complex I and Mediator complexes contained 2, 3, 2, 2 and 4 assayed members, respectively. Complex-level enrichment was assessed against the exact distribution of mean ΔPDS over all equally likely subsets of the same size drawn without replacement from the 150 targets. P values were calculated as probabilities of mean ΔPDS at least as large as the observed value, with Benjamini–Hochberg correction across the five complexes. Fractions of perturbations with ΔPDS > 0 in each complex and their union were compared with the remaining genes using one-sided Fisher exact tests.

METTL3 and METTL14 responses were compared using gene-level log₂ fold changes relative to non-targeting controls. Pearson correlation was calculated across all 18,080 matched genes. Volcano plots used |log₂FC| ≥ 1 and FDR < 10⁻¹⁰. Green-centre markers identify the 30 lowest-P-value predicted DEGs per direction among genes meeting these thresholds in both predicted and experimental data with matching directions. GO biological-process enrichment was performed separately for upregulated and downregulated genes satisfying |log₂FC| ≥ 0.5 and Benjamini–Hochberg-adjusted P < 0.05. Enrichment used upper-tail hypergeometric tests with assay-represented genes mapped to Entrez identifiers as background and Benjamini–Hochberg correction across tested biological-process terms. Terms with adjusted P ≤ 0.05 in both predicted and experimental responses in the same direction were ranked by the larger adjusted P value. The six highest-ranked terms per direction were displayed.

### Ablation study

We systematically evaluated the contributions of foundation model embeddings, prior-knowledge-informed perturbation encoding, fold-change classification granularity and backbone architecture to overall prediction performance through four groups of controlled experiments.

i. Foundation model embedding comparison (Fig. 3a–c): three pretrained single-cell encoders (STATE, scFoundation and scGPT) were used as the cell-state backbone under identical training conditions. Each was evaluated on three benchmark settings: standard single-gene perturbation (H1, K562, Joung; Fig. 3a), cross-cell-line generalization (H1; Fig. 3b) and multi-gene combinatorial perturbation (Norman cmbs0, cmbs1, cmbs2; Fig. 3c). Performance was summarized by mean rank across six metrics (DE Overlap@N, DE Spearman, DE ROC-AUC, PDS cosine, Pearson delta, wMSE).
ii. Perturbation encoder source comparison (Fig. 3d): sixteen encoder configurations were trained, spanning single-source (NCBI+ESM, SPACE-Net+ESM, GO+ESM, GenePT+ESM, Geneformer+ESM, DepMap+ESM and others), two-source (each augmented with DepMap CRISPR scores and ESM) and the three-source GenePT+DepMap+ESM model. All configurations shared the same MultiPerturbationFusion architecture with availability masking for inactive sources. Models were ranked by a composite score aggregating the six core metrics.
iii. Fold-change classification granularity (Fig. 3e): three matched variants were trained on the H1 split under an identical schedule (40,000 steps, batch size 16, cell-sentence length 128, random seed 42), varying only the ordinal classification scheme: non-uniform 7-class labels (Baseline), uniform 5-class grid and uniform 3-class grid. All variants were evaluated on the same six core metrics.
iv. Component ablation (Fig. 3f): three matched variants were trained on H1 under the same schedule as in (iii): Baseline (1D U-Net backbone with 7-class fold-change loss), NoFC (fold-change classification loss removed) and LLaMA (LLaMA Transformer backbone replacing U-Net). All variants were evaluated on DE Overlap@N, DE Spearman, PDS (cosine), DE ROC-AUC, wMSE and Pearson (delta).

### Benchmark methods

All compared methods in Fig. 2 were implemented under the same benchmark setting, including matched preprocessing, predefined training and test splits, and the same expression-level evaluation protocol. For methods that did not directly output a full gene-expression matrix, predictions were converted into post-perturbation expression profiles before evaluation so that the same metrics could be applied across all methods.

#### PertVC

PertVC takes pretrained cell-state embeddings and perturbation features as input. For each perturbation condition, control cells were sampled and paired with the corresponding perturbation representation to construct perturbation-conditioned training examples. The model was trained to predict post-perturbation cellular states and reconstruct genome-wide gene-expression profiles. A fold-change-aware training objective was used to supervise perturbation-induced transcriptional changes. Model performance was evaluated on held-out perturbation conditions using the benchmark evaluation protocol. The model receives pretrained cell-state embeddings together with perturbation features and learns to predict perturbation-induced cellular responses. Predictions were generated for held-out perturbation conditions and evaluated against experimentally measured transcriptomic profiles using the same benchmark metrics. STATE was evaluated using pretrained cell-state embeddings and perturbation features provided by the benchmark framework. The model was trained to predict perturbed cellular states from control-cell representations under the predefined training splits and was evaluated on unseen perturbation conditions. Predicted transcriptomic responses were compared with experimentally observed perturbation outcomes using the same evaluation procedure applied to all methods.

We adopt the perturbation mean baseline introduced by Adduri et al. [15]. For each source cell line (s) and perturbation (p), a perturbation effect vector is computed as the difference between the mean expression of perturbed cells and the mean expression of control cells: 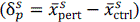. Effect vectors for the same perturbation are then averaged across all source cell lines in which that perturbation was observed, yielding an aggregated effect (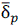). The predicted post-perturbation profile for the target cell line is obtained by adding this aggregated effect to the target control mean: (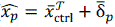), with negative values clipped to zero. For perturbations absent from all source cell lines, the prediction defaults to the target control mean.

#### ContextMean

The context mean baseline computes, for each cellular context, the average gene expression profile across all training perturbations observed in that context. This context-specific mean vector is then used as the prediction for any perturbation applied within the same context.

#### PerturbMean

We adopt the perturbation mean baseline introduced by Adduri et al. [15]. For each source cell line (s) and perturbation (p), a perturbation effect vector is computed as the difference between the mean expression of perturbed cells and the mean expression of control cells: (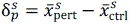). Effect vectors for the same perturbation are then averaged across all source cell lines in which that perturbation was observed, yielding an aggregated effect (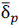). The predicted post-perturbation profile for the target cell line is obtained by adding this aggregated effect to the target control mean: 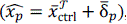, with negative values clipped to zero. For perturbations absent from all source cell lines, the prediction defaults to the target control mean.

#### GEARS

We implemented GEARS[9] using its official repository, selecting the top 5,000 highly variable genes (HVGs) as input features. GEARS employs a graph-based deep learning framework to capture gene relationships and perturbation effects, enabling the prediction of transcriptional responses to single and combinatorial genetic perturbations. After training, the model predicts the post-perturbation expression levels of the selected 5,000 genes. The expression levels of the remaining genes were imputed using their mean expression values in unperturbed control cells to reconstruct the complete gene expression profile.

#### Linear

The linear and additive baselines were implemented using the top 5,000 HVGs as input features[16]. For single-gene perturbation prediction, PCA was performed on training pseudobulk expression profiles to obtain 10-dimensional gene embeddings, with each perturbation represented by the embedding of its target gene. A linear regression model was then fitted using these embeddings, with an L2 (ridge) penalty of 0.1 and a gene-specific intercept corresponding to the mean expression across training conditions. For double-gene perturbations, an additive baseline was used to combine the observed mean expression changes induced by the corresponding single-gene perturbations: ŷ(*A* + *B*) = ȳ*_ctrl_* + Δ*A* + Δ*B*, where ȳ*_ctrl_* is the mean control expression profile, and ΔA and ΔB represent the observed mean expression changes induced by perturbations A and B relative to the unperturbed control. For both baselines, genes outside the selected 5,000 HVGs were assigned their mean expression levels in unperturbed control cells to reconstruct full-transcriptome predictions.

#### STAMP

STAMP [37] is a subtask-decomposition framework that factorizes perturbation prediction into three progressive subtasks: identifying the differentially expressed genes (DEGs) induced by a perturbation, predicting their direction of change, and estimating its magnitude. The three subtasks are learned jointly with intermediate supervision, and the predicted DEGs mask the two downstream subtasks so that direction and magnitude are modeled only on differentially expressed genes. The framework is agnostic to the perturbation representation and accepts any gene-embedding matrix as input; the original study accordingly coupled it with several pretrained or learnable embeddings, including scBERT, Geneformer, scGPT and GEARS-style ontology embeddings, together with a random control. We adopted the scGPT + STAMP configuration, in which each perturbation is represented by the scGPT gene embedding of its target, averaged over the targeted genes for combinatorial perturbations. This is one of the best-performing variants reported by the authors, and we trained it with their recommended settings, using per-perturbation differential expression against matched non-targeting controls as supervision. STAMP thus differs from PertVC in both its prediction target and its representation: it predicts discrete, perturbation-level differential-expression summaries from a single gene-embedding matrix, whereas PertVC predicts the cell-resolved expression response in a pretrained cell-embedding space and encodes perturbations from multi-source biological prior knowledge. Finally, because STAMP outputs differential-expression states rather than an expression matrix, we reconstructed a predicted expression profile for each perturbation by scaling the control pseudobulk by the predicted fold changes on its predicted DEGs, so that the same expression-level metrics could be applied.

#### scFoundation

scFoundation[12] was evaluated as a foundation-model-based perturbation prediction baseline. Following the perturbation prediction strategy proposed in the original study, we used the pretrained scFoundation model as a gene-context feature extractor and coupled it with a GEARS-style perturbation prediction module. For each input control cell, the gene-expression profile was aligned to the scFoundation gene vocabulary and passed through the pretrained model to obtain cell-specific gene context embeddings from the decoder. These embeddings were used as node features in the gene co-expression graph, providing a cell-conditioned representation of gene relationships for downstream perturbation response prediction. The perturbation identity was then incorporated through the GEARS perturbation module, and the model predicted the post-perturbation gene-expression profile for each held-out perturbation condition. In all experiments, scFoundation was used according to the released pretrained setting, while the downstream prediction module was trained and evaluated under the same benchmark splits and expression-level evaluation protocol applied to the other methods.

#### scGPT

scGPT was evaluated using pretrained cell-state embeddings and perturbation features provided by the benchmark framework. For each perturbation condition, control cells were paired with the corresponding perturbation representation to construct perturbation-conditioned inputs. The pretrained scGPT model was fine-tuned to predict post-perturbation cellular states and reconstruct genome-wide gene-expression profiles under the predefined training splits. Predictions for held-out perturbation conditions were evaluated against experimentally measured transcriptomic profiles using the same benchmark evaluation protocol and metrics applied to all methods.

## Data availability

For the construction, training, testing, and application demonstrations involving the unified perturbation data repository, the required single-cell perturbation datasets, reference gene annotations, and other relevant data were sourced from publicly available databases and software platforms. Specifically, the processed genome-scale Perturb-seq datasets for K562 and RPE1 cell lines were obtained from Figshare at https://figshare.com/projects/Mapping_information-rich_genotype-phenotype_landscapes_with_genome-scale_Perturb-seq/131876. The genome-wide Perturb-seq datasets for the HEK293 and HCT116 cell lines (X-Atlas/Orion) were acquired from Figshare+ at https://doi.org/10.25452/figshare.plus.29190726. The single-cell CRISPR screens of DepMap Common Essential Genes in HepG2 and Jurkat cell lines, as well as the perturbation datasets from Norman et al. and Joung et al., were retrieved from the National Center for Biotechnology Information (NCBI) at https://www.ncbi.nlm.nih.gov/geo, corresponding to GEO accession numbers GSE264667, GSE133344, and GSE216481, respectively. The perturbation dataset for the H1 cell line was downloaded from the Virtual Cell Models platform at https://virtualcellmodels.cziscience.com. The reference gene annotations utilized for feature space alignment were sourced from the Ensembl database at https://www.ensembl.org. Source data are provided with this paper.

## Code availability

All codes will be uploaded to GitHub: https://github.com/xCompass-AI/PertVC

## Author Contributions

X.L., G.Y., Y.W., J.L., and G.F. supervised the project. X.L., G.Y., Y.W., J.L., G.F., G.L., T.W., X.Q. J.Y. conceived and designed the study. G.L., T.W., X.Q., Q.Z., S.C., J.Y., S.G., and H.H. designed the algorithm and performed the experiments. J.H., H.W., J.Y.L., Y.L., S.L. provided assistance in designing the model. J.Y., T.W., H.H., S.C., J.Y.L. and J.H. conducted the comparison of different methods for downstream tasks. H.W., and T.W. collected and processed the training data. G.L., X.Q., S.C., J.Y., S.G., H.H., J.H., G.F. and X.L. wrote the manuscript. All authors read and approved the final manuscript.

---

**Supplementary Fig. 1.**
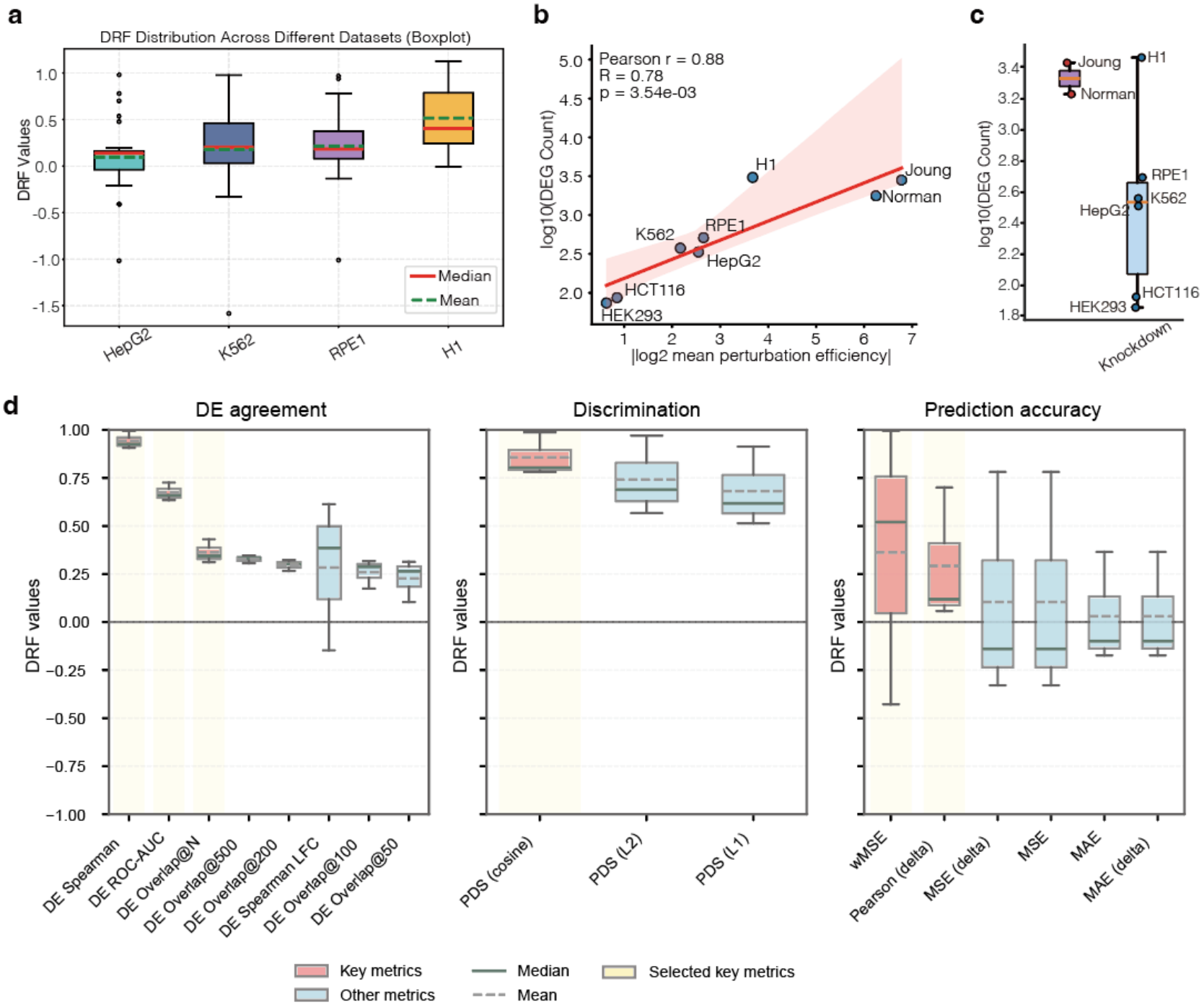
DRF-guided selection of evaluation metrics. **a**, Distributions of discriminative ratio framework (DRF) values for candidate evaluation metrics across four single-cell perturbation datasets (HepG2, K562, RPE1 and H1). Metrics are grouped into three categories: differential expression accuracy, perturbation response discrimination and expression prediction accuracy. Boxes represent the interquartile range, with solid red lines indicating medians and dashed green lines indicating means. Gray dots represent outliers. Positive DRF values indicate discrimination in the intended direction under the DRF definition. **b,** Relationship between perturbation efficiency, measured as the absolute log2 fold change (|log2FC|), and the log10-transformed number of differentially expressed genes (DEGs). The red line represents a linear regression fit, and the shaded region indicates the 95% confidence interval. Pearson’s correlation coefficient (r), coefficient of determination (R²) and associated P value are shown. Each point represents a dataset and is labeled accordingly. **c**, Comparison of perturbation efficiency between overexpression and knockdown datasets. Perturbation efficiency is quantified as |log2FC|, with red and blue points representing overexpression and knockdown datasets, respectively. Each point represents a dataset. The y-axis indicates the magnitude of the perturbation-associated expression change. **d**, Distributions of DRF values for candidate evaluation metrics in the H1, K562 and RPE1 datasets. Metrics are grouped into three categories: differential expression accuracy, perturbation response discrimination and expression prediction accuracy. The six selected metrics—DE Spearman, DE Overlap@N, DE ROC-AUC, PDS (cosine), weighted mean squared error (wMSE) and Pearson (delta)—are highlighted by red boxes with pale yellow shading, whereas the remaining metrics are shown in blue. Solid red lines indicate medians, dashed green lines indicate means, and the horizontal gray line denotes DRF = 0.

**Supplementary Fig. 2.**
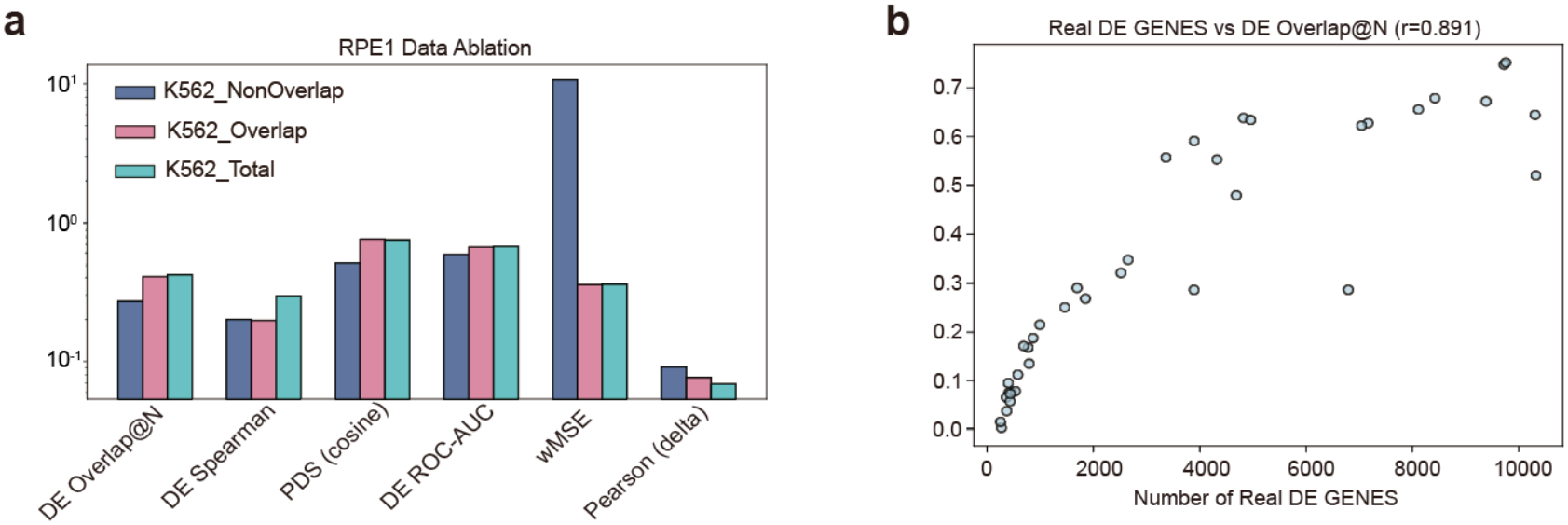
Effects of perturbation overlap and transcriptional response strength on cross-cell-line prediction performance. **a**, Effects of perturbation overlap on cross-cell-line prediction performance using RPE1 as the source cell line and H1 as the target cell line. PertVC models trained on overlapping perturbations, non-overlapping perturbations, or their combination were compared across differential expression agreement, perturbation response discrimination, and expression prediction accuracy metrics. **b**, Relationship between perturbation response strength and prediction accuracy. Response strength was approximated by the number of experimentally observed differentially expressed genes (DEGs), and prediction performance was evaluated using DE Overlap@N. A strong positive correlation was observed between the number of DEGs and DE Overlap@N (Pearson’s r = 0.891).

**Supplementary Fig. 3.**
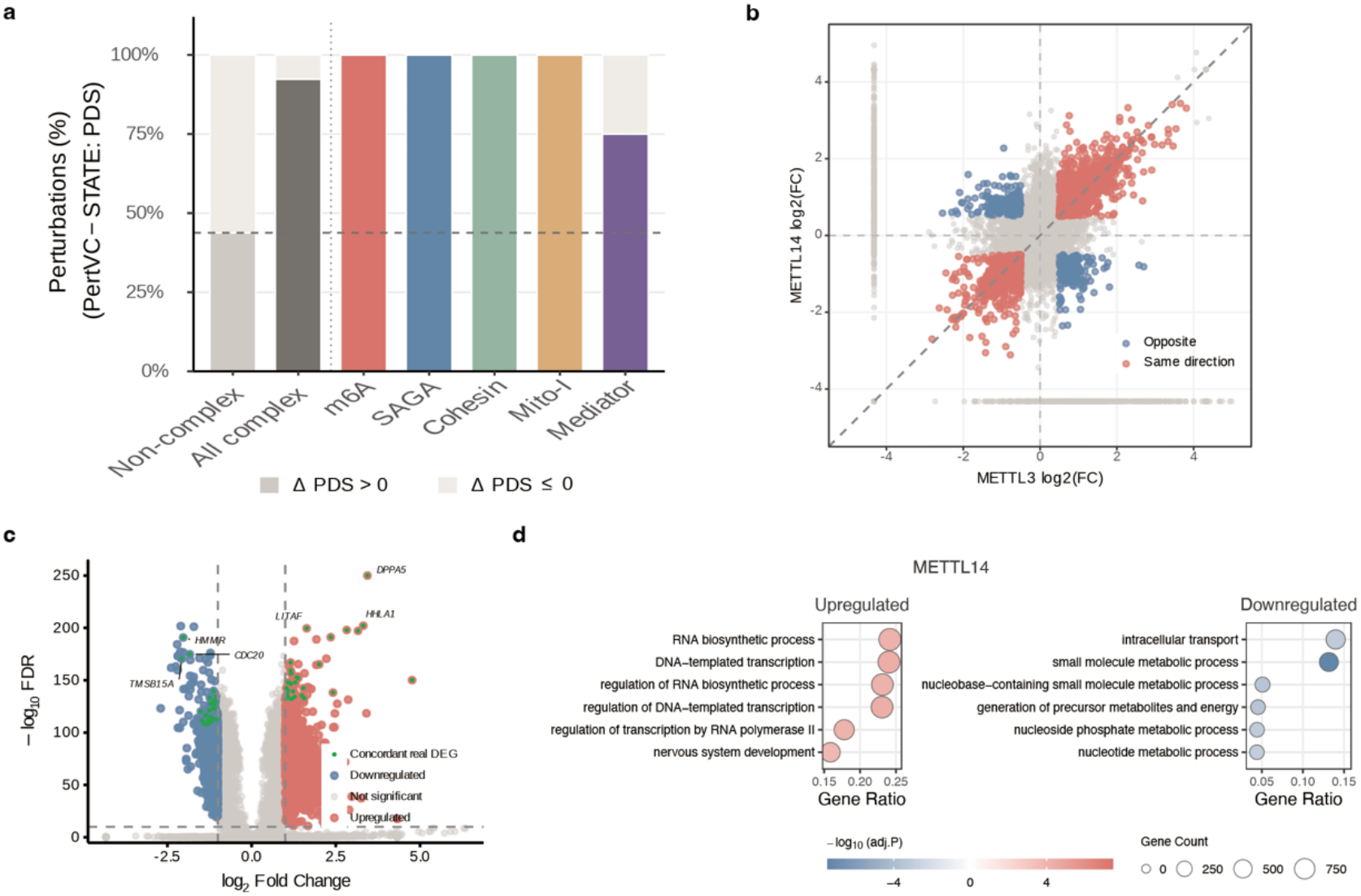
Protein-complex enrichment and transcriptional response consistency following m6A methyltransferase perturbations. **a**, Fractions of perturbations with positive differences in perturbation discrimination score (ΔPDS = PDS(PertVC) − PDS(STATE)) for the five complex gene sets, their union and the remaining genes. Coloured and pale segments indicate ΔPDS > 0 and ΔPDS ≤ 0, respectively. The dashed line marks the remaining-gene reference (60/137, 43.8%); the complex union contains 12/13 positive deltas (92.3%; one-sided Fisher exact test, P = 0.000693). **b**, Comparison of PertVC-predicted gene-level log2 fold changes following METTL3 and METTL14 knockdown. Predicted transcriptional responses show a positive Pearson correlation (r = 0.598), with 98.3% of shared predicted differentially expressed genes exhibiting concordant directions of change. **c**, Volcano plot of PertVC-predicted transcriptional responses to METTL14 knockdown. Red and blue points indicate predicted upregulated and downregulated genes, respectively, meeting the specified significance criteria. **d**, Gene Ontology (GO) enrichment analysis of predicted upregulated and downregulated genes following METTL14 knockdown. Dot size represents gene count, and color indicates −log10-transformed Benjamini–Hochberg-adjusted P values.

**Supplementary Fig. 4.**
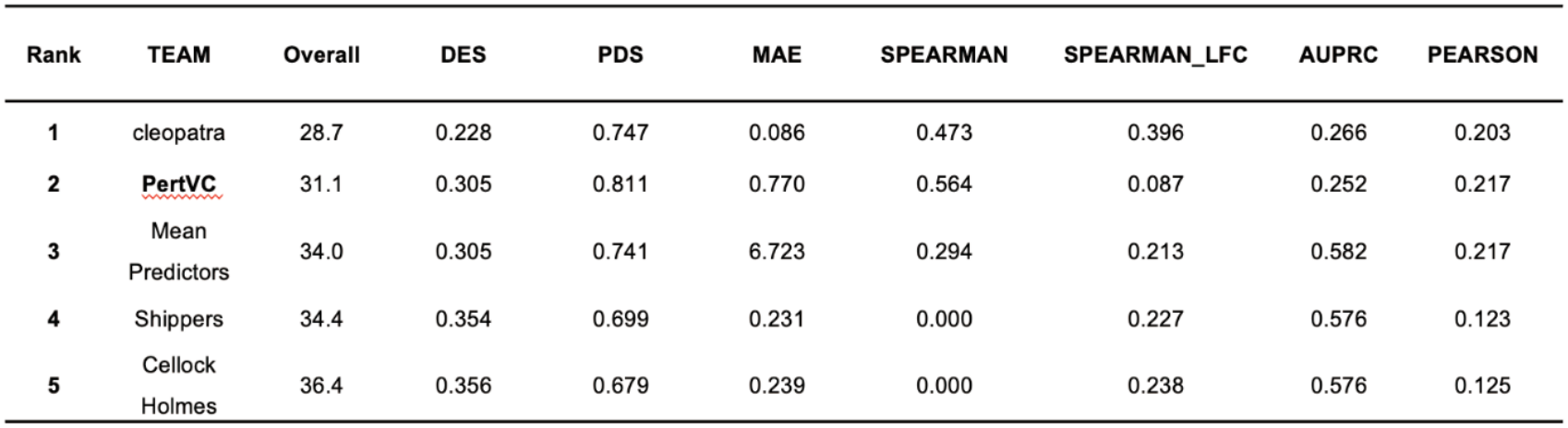
PertVC achieves second place in the 2025 Virtual Cell Challenge Generalist Track. Official final leaderboard of the 2025 Virtual Cell Challenge Generalist Track, showing the rankings and evaluation metrics of participating teams. PertVC achieved second place overall, with a composite score of 31.1. Notably, PertVC obtained a PDS score of 0.811 and a Spearman correlation of 0.564, demonstrating strong performance on these evaluation metrics. The leaderboard also reports DES, mean absolute error (MAE), Spearman correlation of log fold changes (Spearman LFC), area under the precision–recall curve (AUPRC), and Pearson correlation.

